# Intragenic suppression of a dominant zinc finger mutant transcription factor

**DOI:** 10.64898/2026.12.22.776160

**Authors:** K. Mukherjee, L. Xue, S. Chinta, E. Baljinnyam, S.G. Marro, K. Kelley, J.J. Bieker, M. Siatecka

## Abstract

Transcription factors contain domains that can cross regulate their activity in *cis*. EKLF/KLF1 plays a critical role in erythroid expansion and differentiation by controlling target genes across all aspects of red cell development. Of particular utility in establishing its function has been the mouse neonatal anemia (Nan) mutation (E339D), which resides within its second zinc finger at an amino acid important for DNA binding site recognition. Heterozygous Nan/+ mice express a mixture of hypomorphic and neomorphic expression patterns due to restricted recognition of WT binding sites and novel recognition of ectopic sites by Nan-EKLF. A perplexing observation has been that the negatively affected targets are ones that are predicted not to bind Nan-EKLF. We have reproduced these observations in cotransfection assays and have used this to discover that the EKLF transactivation domain is required for such repressive action by the mutant (Nan) zinc finger domain. Using this assay with the repressed BKLF (KLF3) promoter we have mapped a single amino acid, T41, whose mutation (to either A or D) is sufficient to ablate the negative effect of Nan-EKLF. T41 resides in a known CKII phosphorylation site. Testing the importance of this sequence on WT EKLF transactivation shows that T41A has little effect, but T41D abrogates transactivation, indicating that phosphorylation is detrimental to transcription function, but is uncoupled from Nan-EKLF repressive ability. This region encompasses transcriptional activation domains that associate with TFIIH and CBP. Structural modeling suggests that the T41 region is close to the E339 region in solution. To establish the effect *in vivo*, mice were generated that contain the T41A change within the Nan (E339D) allele. These mice show dramatic recovery of red cell parameters. RNA expression analyses show that many genes that are down-regulated in Nan/+ are unaffected in the T41A/E339D mice. Our results demonstrate that mutation at a single amino acid within a conserved sequence near the amino terminus of EKLF can genetically and phenotypically compensate to a significant extent for the deficits generated by the Nan/E339D mutation at EKLF carboxyl zinc finger 2, and thus behaves as a second-site intragenic suppressor. As a general principle, we propose that focusing on a limited set of post-translational modification targets circumvents the need for a saturation genomic editing screen when searching for intragenic compensatory mutations that enable reversion of function.

## INTRODUCTION

Transcription factors are modular proteins with functionally and structurally distinct domains, whereby DNA binding regions are separable from activation/repression regions^1,2^. In many instances, these domains can intramolecularly interact and alter function. For example, the ability of the p53 protein core DNA binding domain to effectively interact with its target sequence can be significantly modified by its C-terminal domain, not just affecting the stability of the DNA interaction but even affecting its target recognition sequence^3^. More subtle are second site mutations that alter the deleterious effect of a primary mutation, classic examples of which include the bacterial TrpA protein^4^. In some cases, this can lead to somatic genetic rescue in mammalian cells^5^, which can clinically compensate for deficits observed in some syndromes^6^.

<u>Krüppel</u>-like Factor (KLF) proteins fall into this modular paradigm^7^. The zinc fingers are highly conserved and recognize a consensus DNA target sequence, whereas the rest of the protein is not conserved across the family^8^, but at the same time contains regions with homology to protein interaction motifs or to post-translational modification sites^9^.

Within this family, of special importance for erythropoiesis is Erythroid <u>Krüppel</u>-like Factor (EKLF/KLF1;^10^), a zinc finger transcription factor that plays a critical role in all aspects of erythropoiesis^11-15^. EKLF/Klf1 binds a tripartite DNA sequence, CCM-CRC-CCN, using three tandem C2H2 zinc fingers at its C-terminus^10,16^. Genetic ablation studies in the mouse show that EKLF-/- embryos are embryonic lethal at E15 due to a profound ß-thalassemia and the low to virtually nonexistent expression of erythroid genes of all categories^12^. Biochemical, molecular, and genetic studies have established that it performs its function by effectively integrating transcription and epigenetic events at target loci^17,18^.

The neonatal anemia mutant mouse (Nan) has been a particularly informative model for structure/function analyses of EKLF^19-22^. The *Nan* mutation maps to the second zinc finger of EKLF within an amino acid critical for proper binding site recognition (E339D). The anemic phenotype is readily apparent in the *Nan*/+ heterozygote, quite unlike the normal appearance of the +/- het. *Nan*/*Nan* homozygotes die earlier than the EKLF-null embryos. These phenotypes are partly explained by molecular analysis showing that the E339D mutation alters *Nan*-EKLF’s cognate site recognition, disabling its ability to activate a subset of promoters bound by WT^21^. However, the altered amino acid within ZnF2 also leads to neomorphic expression of genes not normally expressed in the red cell^23,24^. Increased expression of hepcidin and Irf7 leads to systemic effects that are detrimental to the adult mouse and contributes to its anemia, as these molecules establish a negative feedback loop on erythropoiesis^25^.

Analyses of *in vivo* target transcript levels led to two unexpected observations^21^. One was that *Nan*-EKLF was selectively detrimental to a subset of target genes, even in the presence of WT EKLF; the most extreme case is dematin, whose levels were 25-fold lower in *Nan*/+ samples compared to +/-. E2F2 and BKLF(1b) genes are also dramatically affected, yet others, such as Alas2, are expressed equally well in *Nan*/+ compared to +/-. The second was that the affected targets contained ‘category II’ cognate binding sites; that is, sites not recognized by Nan-EKLF (‘category I’ sites can be bound by either WT- or Nan-EKLF). Of critical differential importance is the identity of the central nucleotide in the nine base pair recognition sequence (CCM-CRC-CCN): WT recognizes an A or G, but Nan-EKLF only a G at that site.

A partial explanation was attained by analysis of *in vivo* binding by EKLF. Remarkably, ChIP analysis of EKLF binding shows that WT EKLF is no longer bound at affected promoters in spite of the heterozygosity of the mutation and the equivalent presence of WT EKLF in the cell^26^. The specificity of the overall 9-bp target recognition sequence in Nan-EKLF is reduced (to NCM-YKC-CYN), leading to ectopic site recognition and binding to a greater number of sites. Given EKLF’s role in transcriptional activation and its pioneering role in opening chromatin^26^, major changes in RNA Pol II pause/release status at select promoters are seen in the Nan/+ cell^27^, and altered recruitment of CBP and the associated histone modifications (e.g., H3K27ac) lead to changes in open chromatin structure.

Given the perplexing range of cellular and expression changes that follow from what is a conservative amino acid substitution, we aimed to understand these more fully at a molecular/biochemical level. We used defined promoter/reporter constructs derived from target genes of interest coupled to select expression of WT, EKLF-E339D, and other variants using established protocols that were then further supported by *in vivo* generation and testing of variants within the Nan/+ mouse. These studies enabled us to discover an unanticipated single amino acid compensatory change, located at the opposite end of the protein, that significantly alleviates the anemic and cellular properties of the Nan/+ erythroid cell, both in culture and *in vivo*.

## RESULTS

### Reproduction and resolution of the dominant Nan effect in cultured cells

A remarkable aspect of the Nan-EKLF effect *in vivo* is its ability to disrupt endogenous binding by WT-EKLF at select promoters^26^. We used cotransfection/transactivation assays in K562 cells^28^ of characterized promoter/reporter constructs^21,29,30^ to attempt to reproduce the endogenous observations (i.e., the selective negative/repressive transcriptional effects of Nan-EKLF) on exogenous templates. Figure 1A shows that altering the ratios of WT/*Nan* EKLF has differing effects consistent with the *in vivo* data and with their binding categories^21^: p21 (category I) is active regardless of EKLF type, but β-globin, BKLF(1b), and AHSP (category II) are more dramatically affected than expected (e.g., 50/50 mix of WT/ *Nan* yielded only 13% activity at the BKLF(1b) promoter). Even though p18 expression is decreased in Nan/+ cells, it is not affected here, suggesting that the Nan-EKLF effect lies outside of the cloned promoter region, further supporting the stringency of the assay. Next, using the BKLF(1b) reporter as a robust readout, we addressed other properties of the *Nan*-EKLF effect. We find that the effect is greater than from simple dilution of the WT plasmid (Figure 1B, compare pH2 vector vs *Nan*-EKLF), and increasing levels of the EKLF proline domain alone has no additional effect beyond the vector. However, although an increase of ZnF domain has a slight negative effect (likely due to physical interference with binding by full-length), it is notable that even this ZnF effect still does not come near the effect of full-length *Nan*-EKLF on this non-binding target. These data show that the transactivation assay mimics the endogenous observations and provides us with a means to decipher the molecular details of the effect.

**Figure 1.**
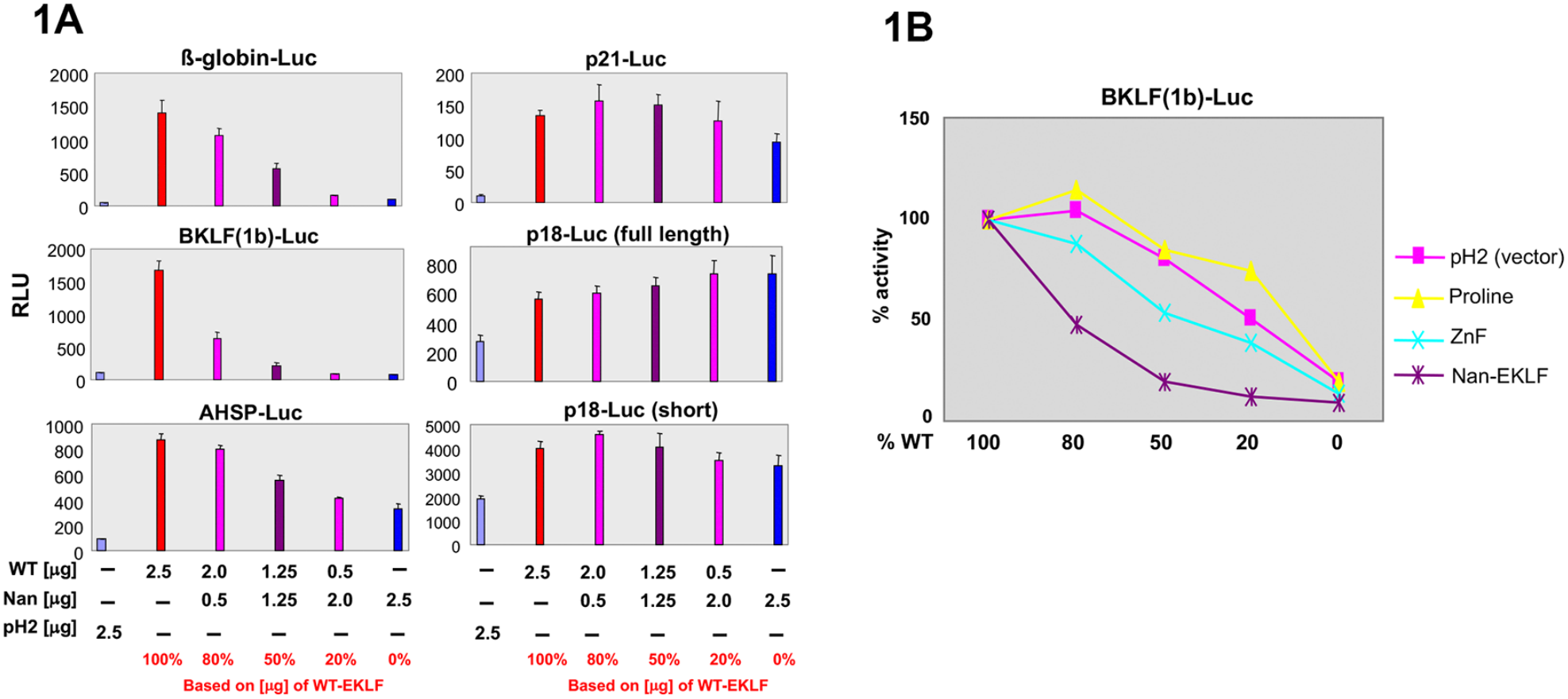
Reproduction of the in vivo Nan-EKLF effect on luciferase promoter/reporters in cotransfection assays. **(A)** Varying amounts of WT-EKLF, Nan-EKLF, or pH2 expression vector were used as indicated, keeping total DNA constant (percentage of WT-EKLF compared to total is tabulated below in red). Luciferase reporters include those with ß-globin, BKLF(1b), AHSP, p21, and short or full length p18 promoters. Readout is luciferase units normalized to cotransfected renilla. **(B)** A constant amount of WT-EKLF expression vector activity was assessed in the presence of varying levels of Nan-EKLF, WT proline domain alone, WT ZnF domain alone, or empty vector (pH2) as indicated, with BKLF(1b) promoter/luciferase reporter. Percent WT is tabulated below. Readout is luciferase units normalized to cotransfected renilla plasmid.

One such more extensive set of tests is shown in Figure 2. We find that transactivation of the BKLF(1b) (category II, thus not activated by Nan-EKLF) luciferase reporter is dose dependent on WT-EKLF; but while keeping the WT-EKLF level constant, inclusion of *Nan*-EKLF is inhibitory (Figure 2A). This effect is not shown by the proline domain or due to a general physical interference by the ZnF domain (WT) with binding (Figure 2A). Unexpectedly, this remains true even when the *Nan* ZnF region (containing the E339D mutation) is used (Figure 2B). These data demonstrate that the inhibitory effect of *Nan*-EKLF requires its proline-rich transactivation domain, even though the *Nan* mutation resides in its ZnF DNA binding domain.

**Figure 2.**
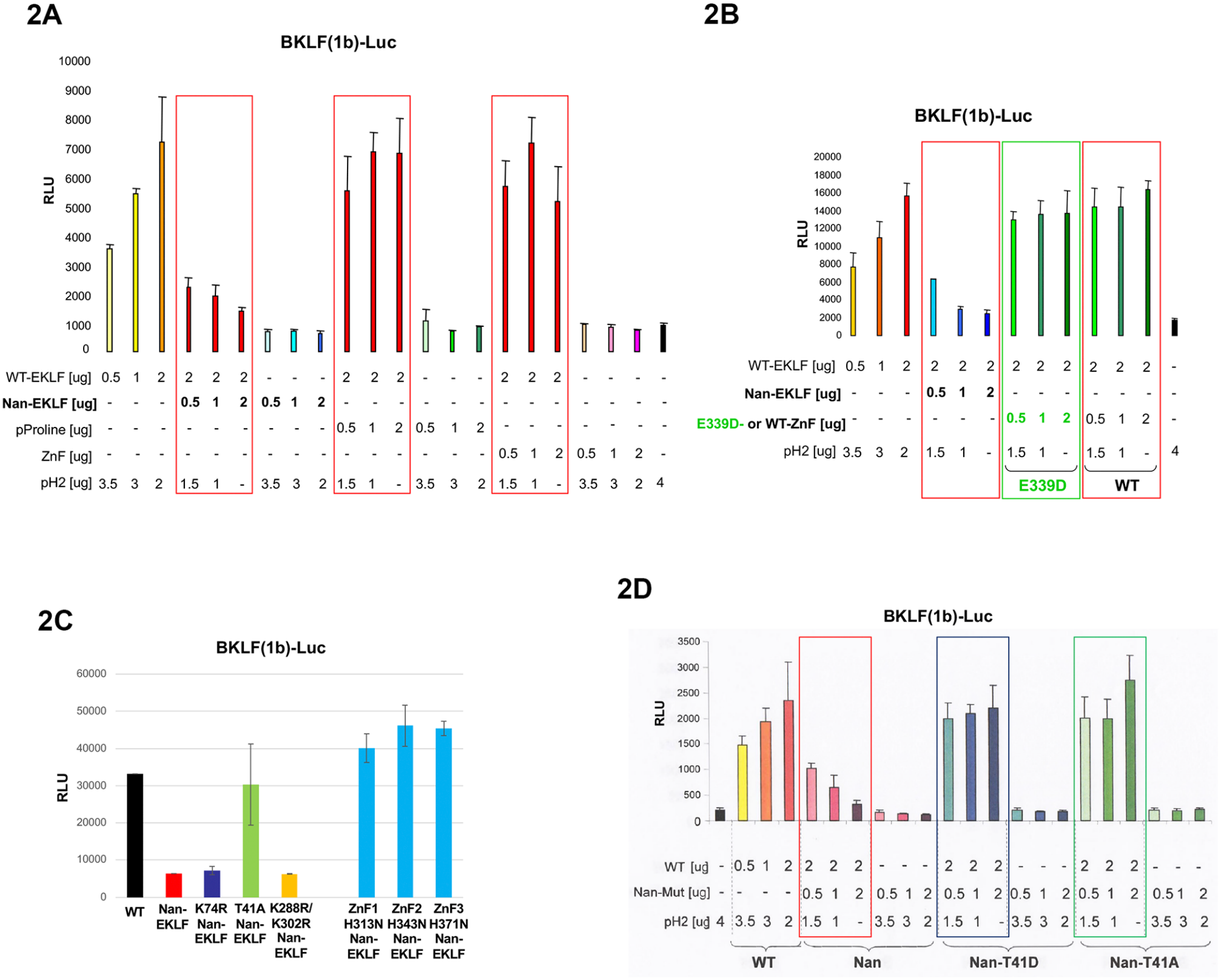
Structural/sequence requirements of Nan-EKLF protein for its repressive effect on the BKLF(1b)/luciferase promoter/reporter in cotransfection assays. Varying amounts of WT-EKLF were tested, then a maximum amount was tested in the presence of competitors using the BKLF(1b) promoter/luciferase reporter. Total DNA was kept constant by addition of empty vector. **(A)** Nan-EKLF, WT-Pro domain, WT-ZnF domain, or empty vector (pH2) competitors. **(B)** Nan-EKLF, WT-ZnF domain, Nan-ZnF domain, or empty vector (pH2) competitors. **(C)** Nan-EKLF, Nan(K74R)-EKLF, Nan(T41A)-EKLF, Nan(K288R/K302R)-EKLF, Nan(H313N)-EKLF, Nan(H343N)-EKLF, or Nan(H371N)-EKLF competitors. **(D)** Nan-EKLF, Nan(T41D)-EKLF, Nan(T41A)-EKLF, or empty vector (pH2) competitors.

This perplexing but exciting observation provided us with the opportunity to map compensatory mutations (ie, more precisely than simple removal of the complete transactivation domain). First, we tested whether the ZnF structure is important, and find it is, as loss of each zinc finger structure (H/N substitutions)^31^ relieves the repressive effect (Figure 2C), suggesting that the DNA binding region configuration is important for this effect. This is of mechanistic interest given that target is not bound by Nan-EKLF.

Second, we incorporated mutations at the already-known EKLF modification sites ((K74 (sumo)^30^, K288 and K302 (acetylation)^32^, and T41 (phosphorylation)^33^) into the *Nan*-EKLF backbone and tested whether the repressive effect was lost. Out of these, only the T41A mutation removes the repressive ability of Nan-EKLF protein (Figure 2C), a result further supported by the titration analysis, wherein we also included tests with a T41D variant as a mimic for phospho-threonine (Figure 2D). These data localize the Nan-EKLF compensatory effect to a single amino acid change near the amino-terminus but suggest that its modification status is not critical for the effect.

### Target sequence requirements for effective repression

We next addressed the importance of the target site configuration and sequence, as our previous studies have shown the E339D mutation results in an altered target sequence that is ‘looser’ than WT^26^. Of critical importance, already noted in the initial publication^21^, the middle nucleotide of the consensus target site, which can normally be a T or C (on the G-rich strand), is restricted to C in Nan-EKLF^21,26,34^. The Bklf promoter contains two critical controlling regions (Figure 3A), one upstream (“1a”) used to generate expression in multiple tissues, and a downstream one that is erythroid restricted (“1b”) and contains sites for EKLF binding^35^, shown by *in vitro* gel shift and *in vivo* ChIP assays^35,36^. Deletion analyses show that their removal decreases its ability to be activated in erythroid cells^35^. We established a series of site-directed mutants at these two sites (Figure 3B) to understand their role in Bklf(1b) expression, specifically whether we could establish promoter alterations that create a site recognized and activated by Nan-EKLF, and/or reverses the inhibitory effect of Nan-EKLF. We focused on changes directed at the middle nucleotide, which is the site of interaction for E339, and thus where the E339D change alters the recognition. In our design, “suboptimal WT” is use of a G at that position, and “suboptimal Nan” is the use of T or G at that position. By these criteria, the upstream site 1, being a category II site, is only recognized by WT-EKLF (as previously demonstrated^21^), but the downstream site 2 is recognized by both WT- and Nan-EKLF.

**Figure 3.**
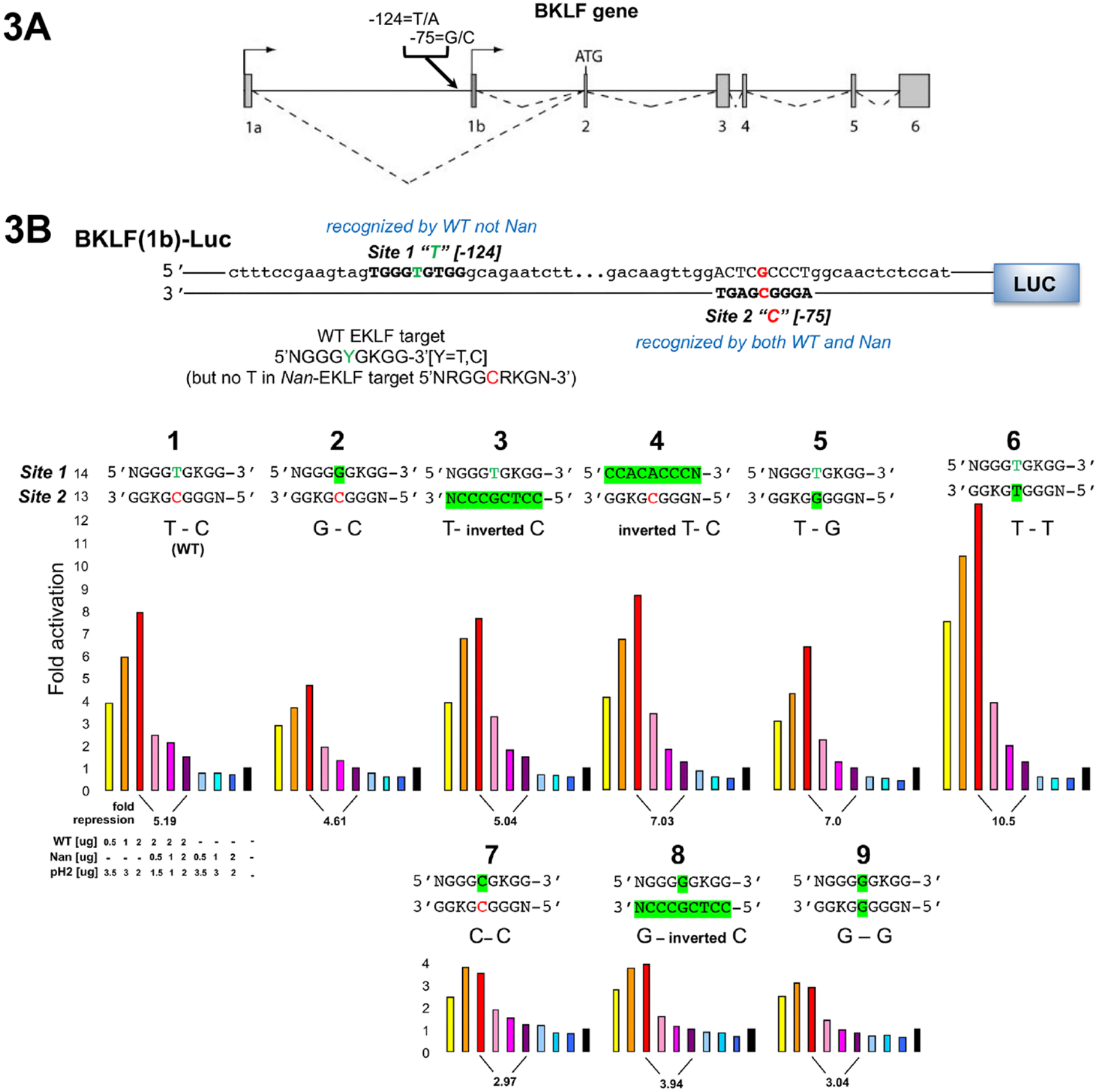
BKLF(1b) promoter target sequence requirements for repressive effect. **(A)** Schematic of the BKLF(1b) gene, showing the locations of introns/exons, including that of the 1a exon generally expressed, as well as the 1b exon that is erythroid-specific. Arrows indicate the transcription start sites. The location of the two EKLF binding sites in the promoter adjacent to the 1b exon are shown. **(B)** *Top*, expanded sites 1 and 2, indicating their sequences recognized by WT and Nan-EKLF. *Bottom*, changes incorporated into the WT type BKLF(1b) luciferase reporter (tests 2-9) are shown in green, indicting their locations in sites 1 and/or 2. Varying amounts of WT-EKLF were tested, then a maximum amount was tested in the presence of Nan-EKLF, keeping total DNA constant by addition of empty vector (as shown in test 1). A diagnostic fold-repression is shown underneath each test as the ratio of WT activity compared to activity after inclusion of the maximum amount Nan-EKLF competitor.

Surprisingly, in no case did we observe the anticipated effects by either of these promoter changes (Figure 3B). Overall, any effects were on the WT activity, yielding lower (suboptimal WT sites, conditions 2 and 8) or higher (two optimal WT/suboptimal Nan sites, condition 6) expression. Notably, this latter test yielded the most effective Nan repression. Orientation had little effect on output (conditions 3 and 4), and inclusion of a suboptimal Nan site had little effect on repression (condition 5). The weakest constructs included two Nan sites (condition 7) or two suboptimal sites (condition 9).

In this context, we can make a number of conclusions: the upstream site (1a, category II) is more important than downstream site (1b, category I) for activation by WT EKLF; none are activated by Nan-EKLF; and although the magnitude changes, the dominant effect of Nan-EKLF is never lost no matter what the construct. These data suggest the exact sequence of the target site is irrelevant to the Nan effect. Although surprising, this is consistent with prior observations^21^.

### Uncoupling of transactivation and compensatory effects

Given its effect on compensation as a suppressor of Nan-EKLF, we investigated the transcriptional role of mouse T41. This amino acid resides in a conserved site that is phosphorylated by CKII^33^. *In vivo* competition experiments showed that the CKII recognition sequence (<u>T</u>QED) plays a role in interaction with a positive-acting factor^37^. In addition, this site is within TAD1^37,38^, a transcriptional activation domain that non-covalently interacts with ubiquitin^39^ and imparts a structure to this region of EKLF. AlphaFold^40,41^ predicts an alpha helical structure within TAD1^15^, but it is of interest here that this region is projected to exist in solution near ZnF2, which is the locale for E339 (Figure 4A). Such proximity is also predicted when using the ESMfold2 prediction tool (Figure 4B) [https://biohub.ai/]. Our earlier studies using GAL-EKLF fusion proteins had shown that this site is important for transactivation^33^, but we wished to test this idea in the present context of full-length EKLF and co-transfection/activation assays. The results after testing of multiple reporters are all similar in that T41A has little effect on EKLF’s ability to activate, but the T41D phospho-mimic variant is much less active, and in some cases inactive (Figure 5). These data suggest that phosphorylation of T41 (possibly by CKII) leads to a decrease (sometimes dramatic) of WT EKLF transcriptional activity. We can conclude that while transcriptional activation by EKLF-T41A vs -T41D (phospho-mimic) are not equivalent, in the present context of compensation, this property is uncoupled from and thus not relevant to the effects seen with the Nan-EKLF data, where either T41A or T41D mutations remove the repressive ability of Nan-EKLF.

**Figure 4.**
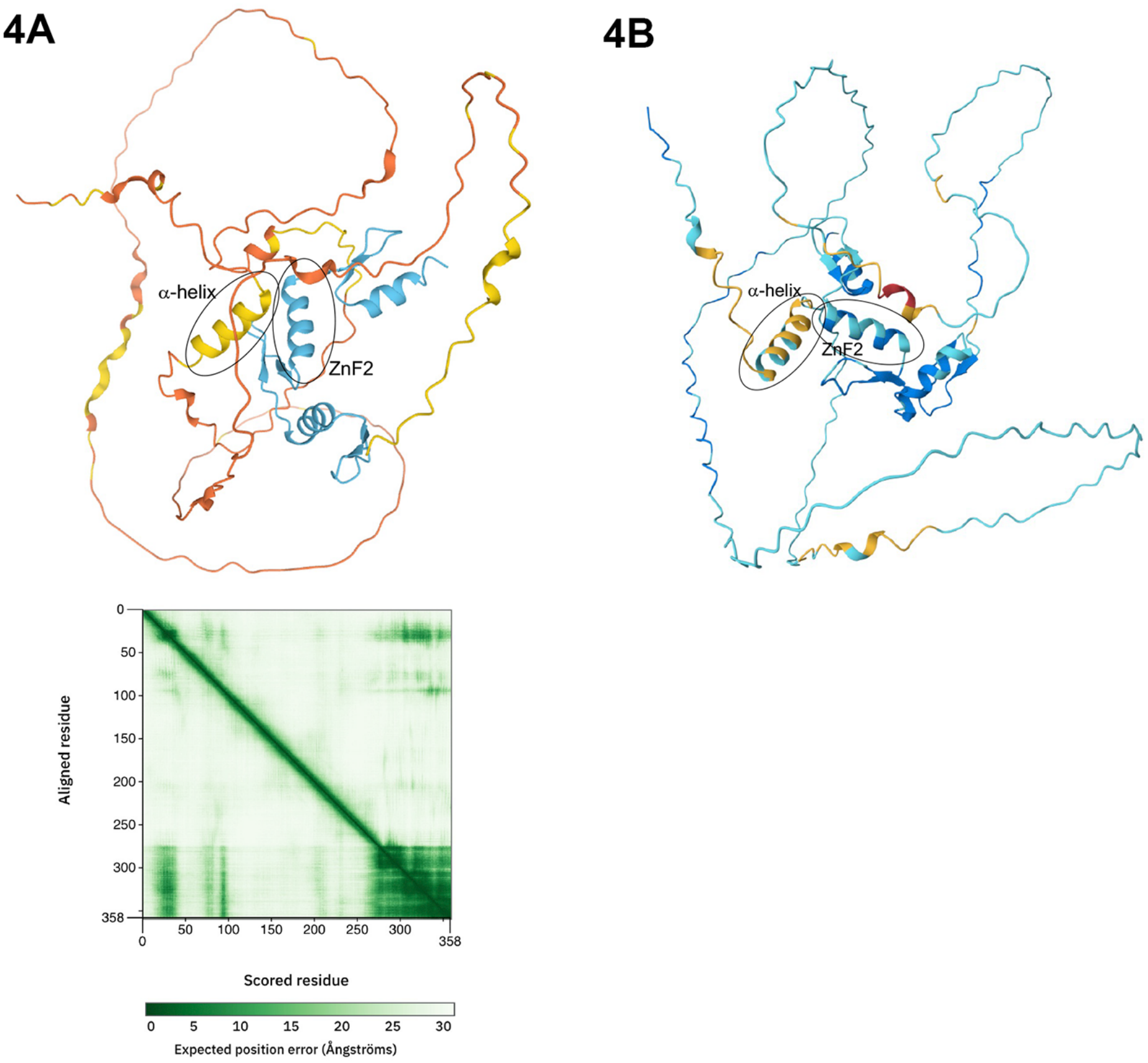
Structural modeling of full length EKLF. (A) *Top*, predicted AlphaFold model, highlighting the location of the α-helical region towards the amino terminus relative to that of ZnF2. *Bottom*, predicted alignment error supporting the relative locations of the ZnF region as well as that of the amino terminal region. (B) Predicted ESMfold2 model, also highlighting the location of the α-helical region towards the amino terminus relative to that of ZnF2. Structural confidence ranges from high (blue) to low (red).

**Figure 5.**
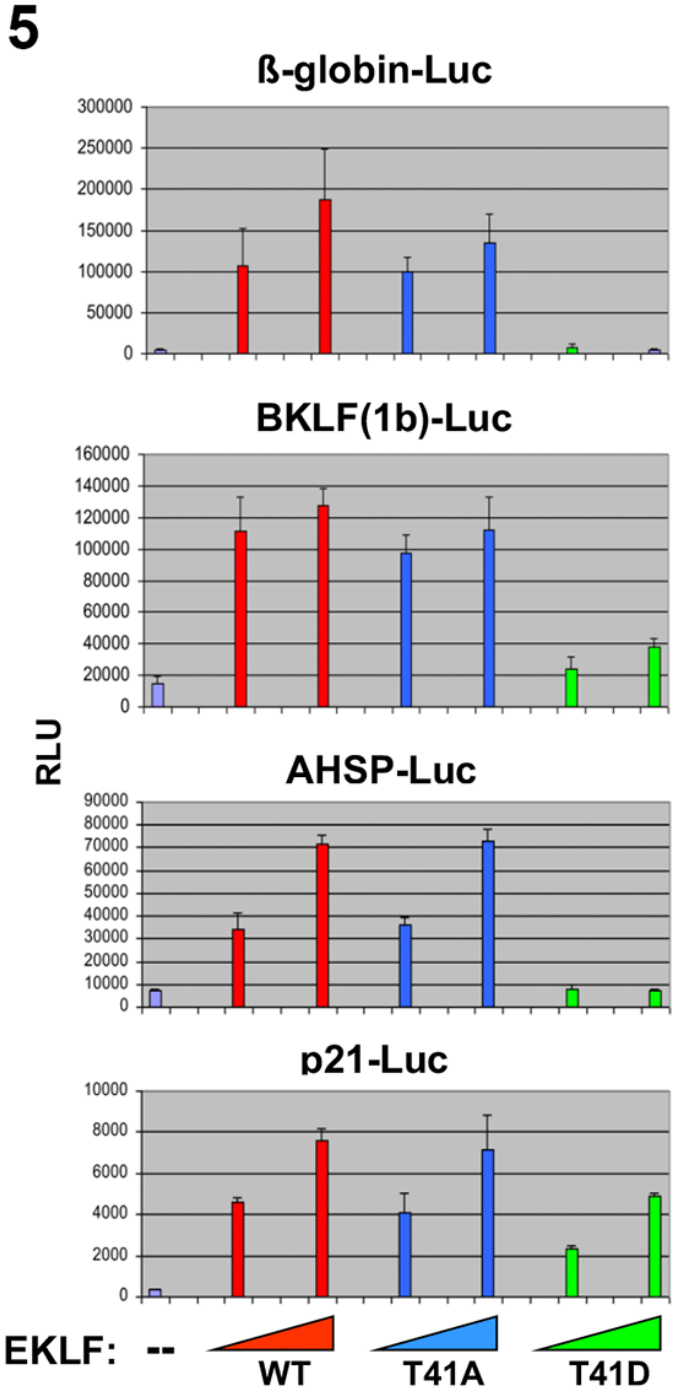
Transactivation by EKLF variants. Increasing amounts of EKLF-WT, -T41A, or -T41D expression activity were tested on β-globin, BKLF(1b), AHSP, or p21 promoter/luciferase reporters. Readout is luciferase units normalized to a cotransfected renilla plasmid.

### *In vivo* tests of compensation

Our studies indicate that the T41A mutation, in the context of Nan-EKLF, can compensate for its transcriptional deficit, but itself has no effect on transactivation. As a result, we focused additional studies on this variant. The ultimate verification for our reversion observations would be *in vivo*. In preparation for making the mice, we established ES cells derived from WT, Nan/+, and Nan/Nan blastocysts (littermates) (modification of^42^). We successfully incorporated the T41A mutation into the Nan/+ ES cells, verified the inserted genomic sequence region, and used microinjection into blastocysts to create the mouse lines. After establishing mouse lines with correct sequences and germline transmission (“MSE” line), we made the appropriate crosses to obtain the desired genotypes and analyzed adult mice and E13.5 embryos from two independent progeny (#78 and #91).

In describing these lines, it is easiest to track each EKLF genomic allele on chr 8^43^, such that ++/++ indicates WT at both T41 and E339, ++/+N is heterozygous for Nan E339D (and thus our comparative label for the original Nan/+ strain), and ++/TN is the Nan het that contains the T41A substitution on the same allele. The Nan line is its own strain (in a C3H background) and has been propagated by intercrosses^19,21,44^; as a result, it has its own CBC parameters^21^. Thus, as we did in our original analyses^21^, we took care to compare any changes to that that seen with WT (++/++) from each mating’s littermates. This is particularly important as in the present context our new strains are in a Bl6/C3H background.

CBC analyses of adult mice show that, as seen in the original Nan/+ analyses^21^, RBC, hematocrit, and Hb levels are lower, and retic counts are higher, in blood from the ++/+N mice compared to WT (Figure 6A).

**Figure 6.**
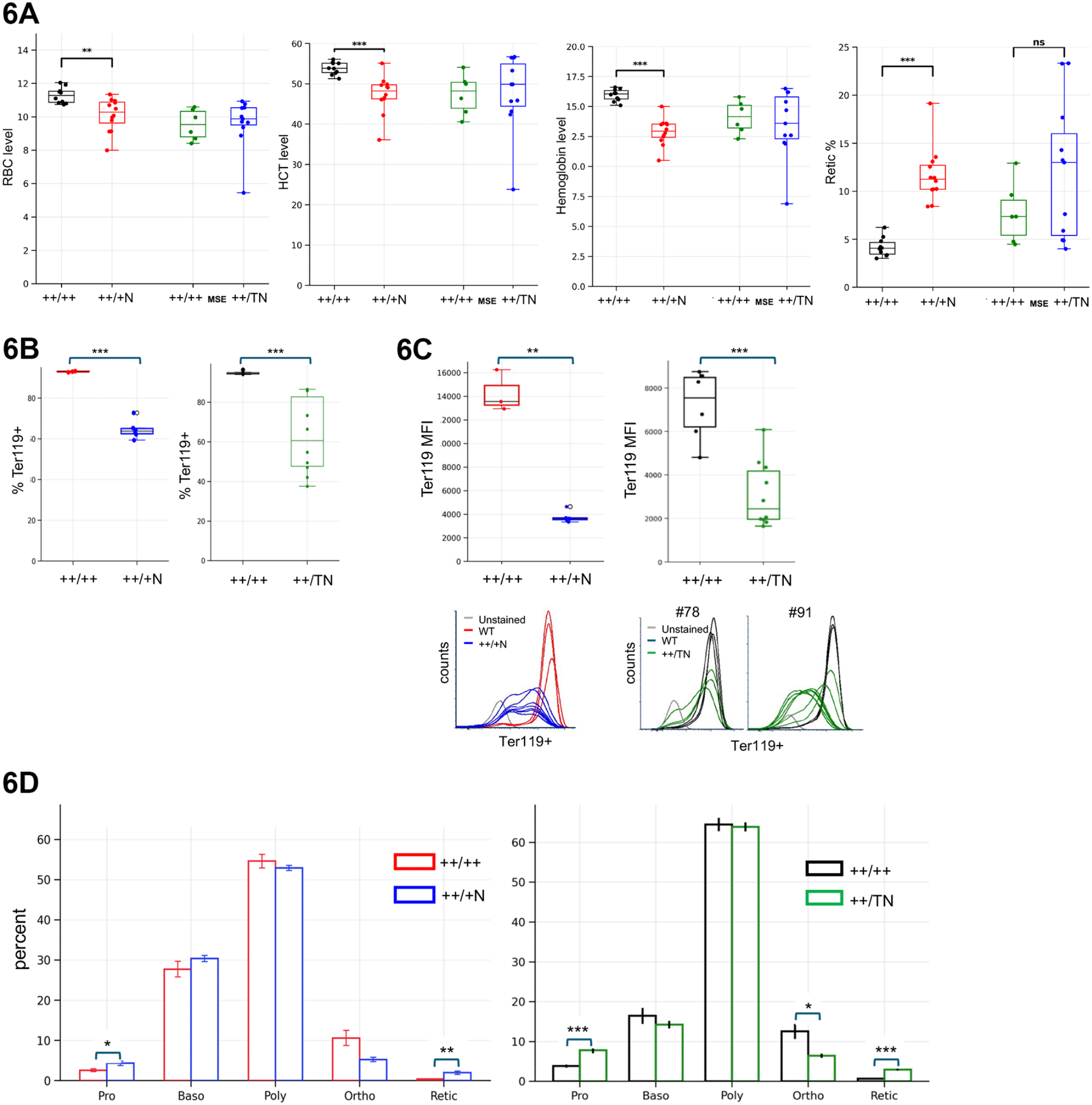
*In vivo* blood parameters. Comparisons are made between the test variants and their WT littermates; in this case ++/+N (Nan strain, E339D) vs ++/++, or ++/TN (MSE strain, T41A/E339D) vs ++/++. **(A)** RBC, hematocrit, hemoglobin levels, and reticulocyte percentage are shown (also see Table S1 ). **p<0.01; ***p<0.001. **(B)** Ter119+ levels, along with their mean fluorescent intensity **(C)** are shown (see Figure S1A). *Below* are scans of counts for the strain being compared. **p<0.01 ; ***p<0.001. **(D)** Differential patterns of erythroid maturation are quantified (see Figure S1B). *p<0.05; **p<0.01 ; ***p<0.001.

Remarkably, this is not the case when comparing the blood from ++/TN mice with its own WT littermates, where parameters are not significantly different except for a slight variance in reticulocyte count (Figure 6A). It is also noted that the baseline CBC parameters for this litter (Bl6/C3H background) are in the same range as that seen with the standard Bl6 strain (Table S1).

A direct analysis of E13.5 fetal liver erythropoiesis shows that, as seen previously^26^, Ter119+ levels in ++/+N mice are closely centered at ~65% of WT (Figure 6B, Figure S1A) with a mean fluorescence intensity (MFI) ~4-fold lower than WT (Figure 6C). In contrast, Ter119+ levels in ++/TN mice exhibit a wide range, with some samples approaching 85% that of WT, and with only a ~2.5-fold lower MFI (Figures 6B, 6C, Figure S1A). Assessing CD44 expression within the Ter119+ population indicates there is a similar maturation population distribution (CD44^hi^ to CD44^mid^) when comparing to its cognate WT in both sets of samples despite the variance in Ter119 levels (Figure 6D, Figure S1B). These data demonstrate there is a partial but significant recovery of erythroid maturation parameters during development in Nan/+/T41A cells compared to Nan/+.

We analyzed gene expression by RNA seq and find that, as noted previously^34^, ++/+N fetal livers exhibit an extensive level of hypomorphic and neomorphic expression changes compared to its WT littermates; however, the number and identity of these changes are altered when comparing ++/TN with its WT littermates (Figure 7A). A close analysis of the data reveals two ways in which these changes are attenuated. First, focusing on genes commonly down- or up-regulated in both, the extent of expression changes in ++/TN is not as dramatic as seen in ++/+N (Figure 7B). Second, genes whose levels are significantly changed (up or down) in ++/+N are virtually unchanged in ++/TN (Figure 7C). Interestingly, and as a category of importance for the Nan mouse phenotype, immune/inflammatory categories that are high in ++/+N erythroid cells^45^ are normalized in ++/TN (Figure S2). These data show that both the number and degree of genotypic changes in Nan/+ are suppressed by inclusion of the T41A mutation.

**Figure 7.**
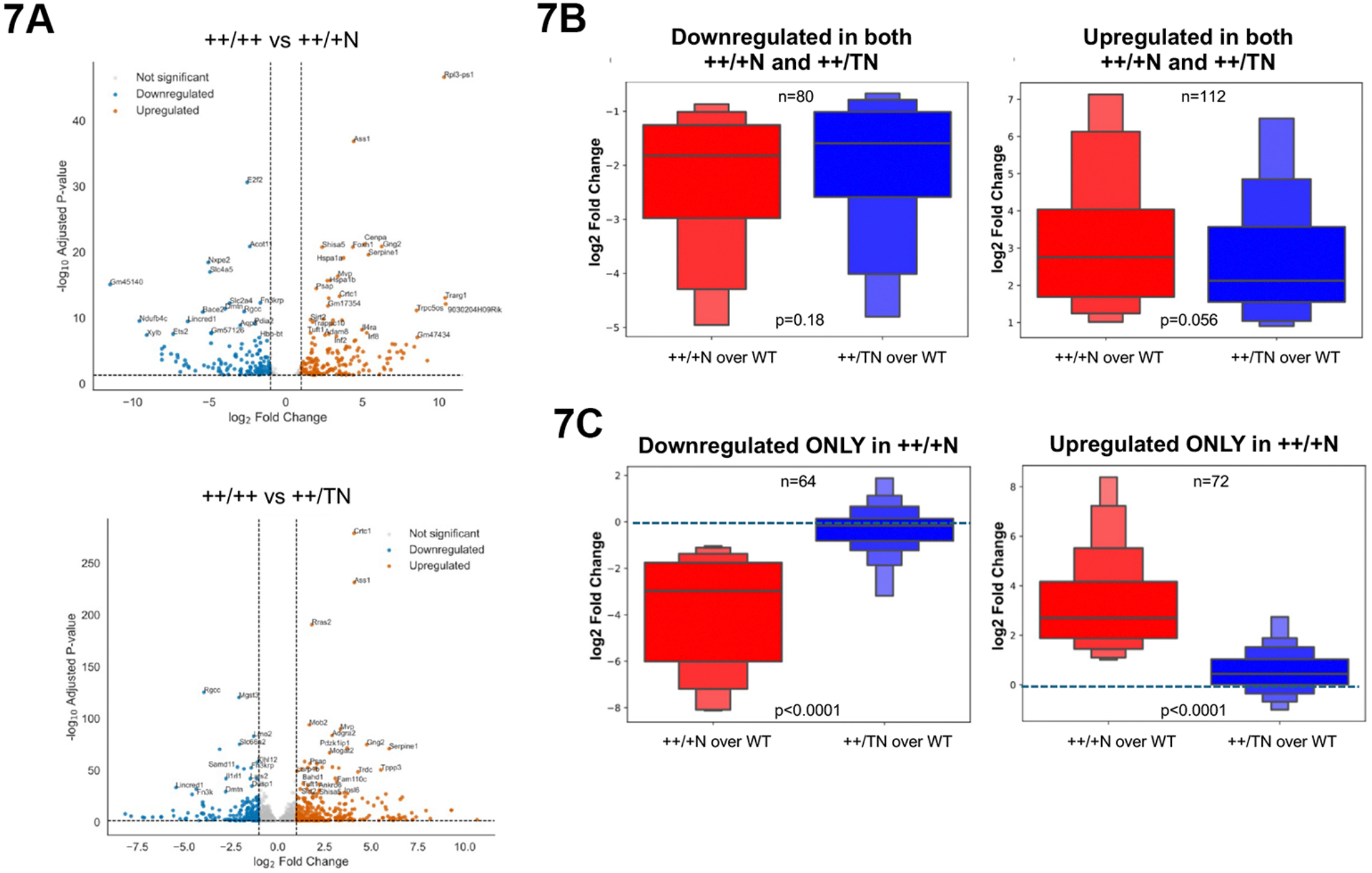
RNA expression analyses. **(A)** RNA seq volcano plot for [++/++ vs ++/+N] or [++/++ vs ++/TN]. **(B)** Direct comparison of genes (from (A)) that are downregulated or upregulated in both ++/+N and ++/TN. **(C)** Direct comparison of genes (from (A)) that are downregulated or upregulated only in ++/+N (also see Figure S2).

Collectively, these *in vivo* data support the *in vitro* observations and show that mutation at a single amino acid within a conserved sequence near the amino terminus of EKLF can genetically and phenotypically compensate to a significant extent for the deficits generated by the Nan E339D mutation at the EKLF carboxyl zinc finger 2, and thus behaves as a second-site intragenic suppressor.

## DISCUSSION

We have reproduced the ability of EKLF/E339D to repress transcription by WT EKLF at selected promoters in transfected cultured cells, and used this system to identify a compensatory change at the opposite end of the protein that obviates the repression. This compensatory effect is retained *in vivo*, enabling recovered blood parameters and RNA expression patterns to approach WT levels. EKLF/T41A/E339D provides an example of second-site intragenic suppression, an effect described in classical studies in bacterial systems such as the *TrpA* locus^4^, and in identification of compensatory second site suppressors for the p53 and Hsp70 transcriptional regulators^46,47^. The present change resides at a conserved CKII phosphorylation site (TQED) near the amino terminus (T41)^33,37^. Our studies directly implicate a role for the T41 region in function/activity of EKLF. Interestingly, the T41A change, which removed the repression, has little effect on EKLF transactivation itself, unlike a T41D change.

Our study provides a paradigm for use of prior structural/modification knowledge to suppress the effects of a deleterious mutation, enabling re-establishment of near-wild type function. In this case, focusing on a limited set of post-translational modification targets circumvents the use of a saturation genomic editing screen to search for intragenic compensatory mutations that enable reversion of function. More generally, such an approach can serve to illuminate genotype-phenotype relationships (discussed in^48^). Naturally occurring second-site suppressors in hematopoiesis, classified as a somatic genetic rescue events^5^, do not arise often, but can lead to a selective advantage that enables the rescued cells to clonally expand and even offset the pathogenic phenotype^49^. Our study provides an example of how this could occur *in vitro* and *in vivo*.

Given the linear distance between T41 and E339, and the predicted disordered status of aa 19-291, it may be difficult to understand the nature of this intragenic suppression. T41 is located within the EKLF transactivation domain, specifically “TAD1” aa 19-60 (mouse numbering^37^), whereas E339 is in zinc finger 2 (aa 318-347). There are two relevant points. One is that AI models suggest these two regions are near each other in solution. Two is that the TAD1 region is the site of a non-covalent interaction with ubiquitin (UBI)^39^. AI modeling of the interaction between TAD1 and UBI shows a remarkable similarity to the actual NMR structure, one that is slightly modified when a TAD1/T→A change is incorporated (not shown). Any role of this predicted change in the present context is highly speculative without direct testing. Physiologically, ubiquitin is present at a high (~40 uM) concentration in the red cell^50^, which also contains levels of 2’3’DPG that are sufficient to inhibit CKII activity^51^. CKII inhibition may be critical for optimal EKLF function, consistent with our finding that the T41D phosphomimic is virtually inactive. These singular properties suggest that the erythroid milieu not only affects cellular, but also transcription factor, function.

The p62 subunit of TFIIH and the CBP protein also bind to the amino terminal region of EKLF, although to TAD2, which is adjacent to TAD1^38^. Binding imparts a semi-helical extended conformation to this unstructured area. Given the importance of TFIIH in transcription initiation, and of the EKLF-CBP interaction in establishing/controlling EKLF transcriptional activation and epigenetic consequences^32,52,53^, it is possible that altering this layout is involved in the present suppression of Nan-EKLF mutant properties.

In this context, it has been noted that the erythroid cell contains over an order of magnitude excess of co-repressor proteins relative to co-activator proteins such as CBP (on average, 40,000 vs 1000;^54 55^. EKLF is present at ~8000 molecules/cell^56^. Given that there also appear to be ~8000 binding sites for EKLF^26^, this would suggest that loss of 50% WT protein, as seen in the Nan/+ heterozygotes, may be detrimental to a subset of genetic targets, particularly those with lower affinity in such a repressive nuclear environment. For example, EKLF/E339D binding affinities to cognate sites in the dematin or E2F2 promoters are up to 5-fold lower than WT under conditions where there is no significant difference in binding to the p21 promoter^25^. On the other hand, binding affinities by EKLF/E339D to ectopic sites can be up to 10-fold higher than WT for these novel sites^25^. As a result, any subtle disruption of this equilibrium, perhaps following altered protein/protein interactions by EKLF/E339D vs EKLF/T41A/E339D, might enable (at least a partial) re-establishment of the correct stoichiometry and proper recruitment for optimal target gene expression, especially given the limiting number of co-activators in the red cell.

At the other end of the EKLF molecule, our analyses show that each zinc finger structure is important for the repressive effect by EKLF-Nan (E339D). Other studies have shown that the zinc finger structure is irrelevant for interactions with HIRA^57^, H3.3^53^, or Sin3a^31^, hence these molecules are less likely to be playing a role in the revertant function.

Links have been established between mutant or haploinsufficient levels of KLF1 and altered human hematology and anemia^12,15,17^. Our observations are specifically relevant to an anemia-causing mutation in humans that maps to the same site (CDA type IV; E325K)^58^. Specifically, our prediction is that mutating T23 in human CDA/KLF1 will provide second-site intragenic suppression and a (partial) reversion to WT function.

## METHODS

### Cells and expression assays/analysis

K562 cells were cultured in RPMI medium 1640 supplemented with 10% fetal bovine serum (Corning) and 0.5% penicillin-streptomycin. Expression and reporter plasmids have been previously described^21,29,30,32,59^. Mutagenesis was performed with the Quick-change kit (Stratagene). Mutations were confirmed by DNA sequencing, and protein expression was verified by western blot of post-transfected extracts (expression tests from prior constructs are shown in^21,32,59^; from new constructs (Figure 2C) are shown in Figure S3).

Reporter assays were performed after cotransfection of suitable expression, reporter, and control gene constructs into K562 cells, seeded in 12-well plates, with DMRIE-C (liposome reagent; Life Technologies)^60^. Plasmid pRLTK (Renilla) (Promega) was included as a normalization control for transfection efficiency. After 36 h of incubation, cells were lysed and assayed for luciferase activities with a dual-luciferase system (Promega). Luminescence was quantified with a luminometer (GloMax 96 microplate; Promega). The results are the average of at least three experiments each performed in triplicate.

Total RNA was purified with a Qiagen RNeasy kit. RNA isolation, cDNA synthesis, and RT-qPCR was performed using published procedures^21,61^.

### Mice husbandry and manipulations

The Nan mouse strain (Klf1^Nan^/Klf1^+^) was used for all experiments in this study^19-21,44^. As noted previously, Nan/Nan homozygous mice die by ~E10. As hematologic values do not differ between sexes^21^ we did not genotype the sex of the embryos. The adult heterozygous Nan mouse is designated Nan/+ and the strain is fully inbred (C3H/101 background). Embryos are generated from intercrosses between Nan/+ males and +/+ females from within the same strain, and all expression and phenotypes were compared within the same strain. Mice were sacrificed at embryonic day E13.5 and fetal livers were removed and dispersed to single cells for analysis^62^. All animal experiments were approved by the IACUC committee at Mount Sinai.

We established ES cells derived from WT, Nan/+, and Nan/Nan blastocysts (littermates) using a modification of^42^, including the use of Acid Tyrode’s solution and PD98059 Mek1 inhibitor. Mouse embryonic stem cell culture was performed as described^63,64^.

The T41A substitution was introduced into the Nan/+ ES line (Nan+13-5) at the Stem Cell Engineering CoRE at the Icahn School of Medicine at Mount Sinai, as described in Figure S4 (oligos listed in Table S2). Briefly, recombinant S. pyogenes Cas9 nuclease (IDT, #1081059) and a synthetic single guide RNA (sgRNA; Synthego) targeting Klf1 exon 1 (mm39, chr8:85,628,718-85,628,741) were pre-assembled as a ribonucleoprotein (RNP) complex and combined with a single-stranded oligodeoxynucleotide (ssODN) donor (IDT) to direct homology-directed repair (HDR). The RNP-donor mix was delivered into 2 × 10^6 cells by nucleofection (Lonza P3 solution, program CG104). Nucleofected cells were plated onto mitotically inactivated MEF feeders in medium supplemented with mLIF (50 ng/ml) and held at 32 °C for 48 h before return to standard culture. The donor introduces ACC→GCA at the T41 codon (p.T41A) together with a silent CAG→CAA substitution, which disrupt the PAM and the seed region of the protospacer respectively, so that the edited allele is not re-cut. Editing in the pool was assessed by PCR amplification across the targeted region followed by Sanger sequencing, with deconvolution of chromatograms using the Inference of CRISPR Edits (ICE) tool (Synthego)^65^, and confirmed by targeted next-generation sequencing (NGS). Cells were then seeded at clonal density and 47 clones were expanded and screened by Sanger sequencing of the exon 1 amplicon using primer SP134_SeqR. T41A/E339D ES cells were successfully generated; these cells are designated T+N+ (T41A/Nan). All nucleotide changes were verified by genomic sequencing.

The MSE strain (MSE2307E) was established by microinjection of normal karyotype T41A/E339D (T+N+) ES cells (clone SC31) into C57Bl/6J inbred mouse blastocysts, then implanted into pseudo-pregnant Swiss Webster (Taconic Farms) female mice^66^. Successful generation was verified by genomic sequence analyses. Out of three founders, one established successful germline transmission after crossing with Bl6. As a result, the background for all progeny is Bl6/C3H. Because the targeted ES-derived allele was transmitted into a C57BL/6 background in which the complementary allele is wild type at both positions, animals heterozygous at both loci necessarily carry T41A and E339D on the same allele; by tracking genomic alleles the genotype is therefore designated ++/TN. ++/TN intercrosses were used to propagate the line. WT littermates were used as the internal ++/++ control for all expression and phenotypic comparisons.

CBC parameters were performed by the pathology lab at the Center for Comparative Medicine and Surgery at Mount Sinai.

### Genotyping

Genotyping was performed on 20 ng genomic DNA isolated from tails by PCR analysis using Mbo1 digestion of the product for E339/Nan^21^ or using diagnostic oligonucleotide primers for T41A (Table S2).

### Flow cytometry

Primary cells from littermate WT and Nan/+ E13.5 fetal livers were stained for FACS with 1:100 dilution of the following antibodies: anti-Ter119-APC and anti-CD44-FITC^61^. Flow Cytometry data was analyzed by FCS Express, and gating was performed based on unstained and single-color compensation controls from the same samples, using the same dyes and within the same experiment. Cell populations were gated for erythroid differentiation stage based on CD44 expression and cell size^26^.

### RNA-seq

Total RNA was isolated using the Trizol method and purified using the Qiagen RNA-easy column purification. RNA samples were treated with TURBO-DNase (Invitrogen) for 1h at 37ºC following manufacturer’s instructions. polyA enrichment was performed using a NEBNext polyA magnetic isolation (NEB) method following which the polyA enriched RNA was used to prepare sequencing libraries using a NEBNext-Ultra II RNA-seq (NEB) library protocol. Libraries were quantified by Qubit and QC was performed using Bioanalyzer and Tapestation (Agilent). Samples were sequenced using an Illumina Novaseq. Data analysis was performed by mapping the reads to the mm39 genome build using Salmon^67^ and count normalization and differential gene expression was performed using DESeq2^68^. GO and pathway analysis was performed using Enrichr^69^.

## ACKNOWLEDGEMENTS

JJB was supported by NIH R01 DK046865. Some experiments were supported by the Stem Cell Engineering Core (RRID:SCR_027503) at the Icahn School of Medicine at Mount Sinai. We acknowledge the qPCR facility, Minerva/bioinformatics core, and the mouse genetics facility at the Icahn School of Medicine at Mount Sinai.

We are grateful for discussions with James Omichinski (University of Montreal), Klaudia Kulczynska-Figurny and Piotr Wawrzyniak (Adam Mickiewicz University), and present/former members of the Bieker lab.

