## Supplemental Figs and Tables for "Intragenic suppression of a dominant zinc finger mutant transcription factor"

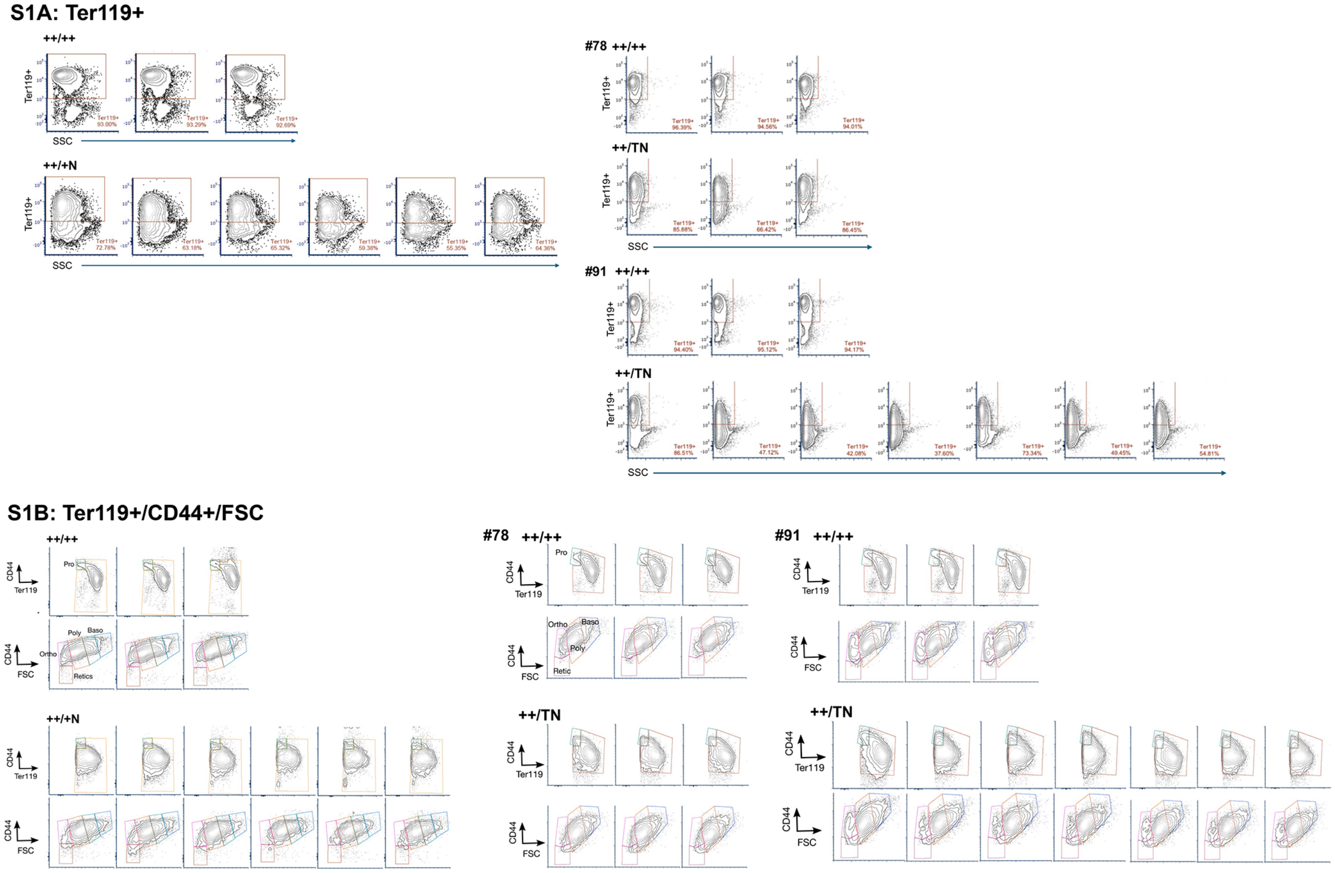


**Figure S1. FACS scans for data in Figure 6.**
**(A)** Ter119 analyses for all mice; **(B)** Ter119+ coupled to CD44+ and forward scatter (FSC) for all mice in (A).

# S2

++/TN vs ++/+N

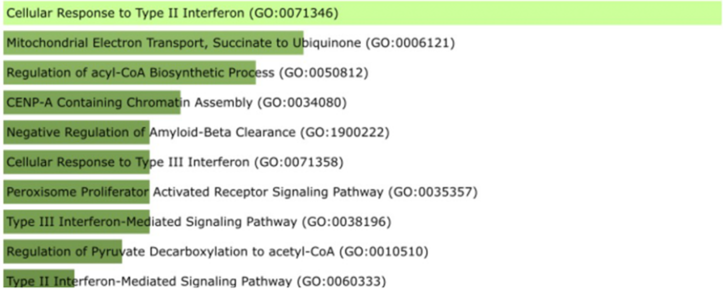


**Figure S2. Gene ontology analysis.**
RNA seq data from Figure 7C was analyzed using Enrichr to generate categories of altered gene expression upon comparison of genes upregulated in ++/+N that were brought back down to near normal levels in ++/TN.

# S3

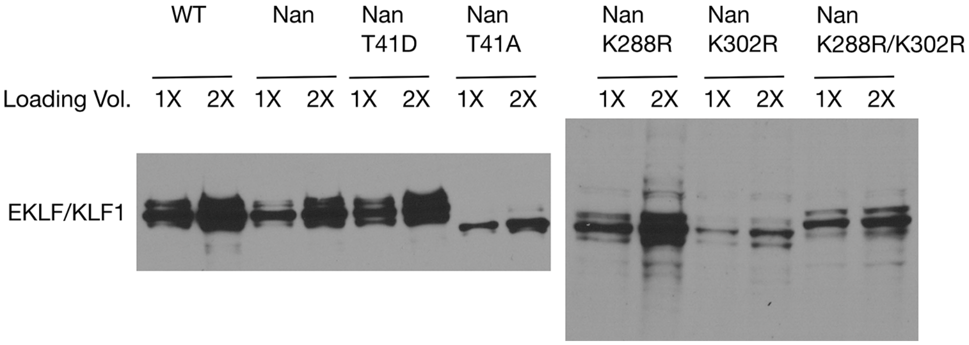


**Figure S3. Expression tests of new constructs.**
Western blots of extracts from cells transfected with Nan(K74R)-EKLF, Nan(T41D)-EKLF, Nan(T41A)-EKLF, Nan(K288R/K302R)-EKLF, are shown compared to WT-EKLF and Nan-EKLF after probing with anti-EKLF antibody (others are already published [21,32,59]).

**S4A**

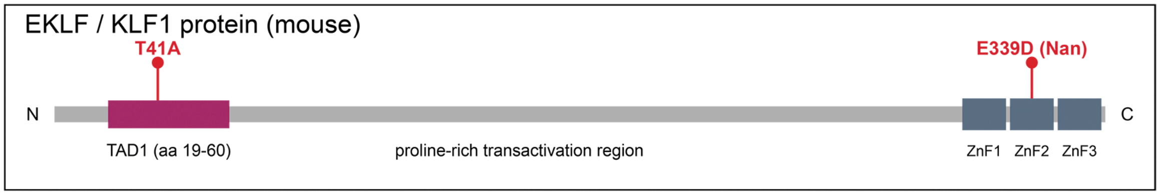


**S4B**

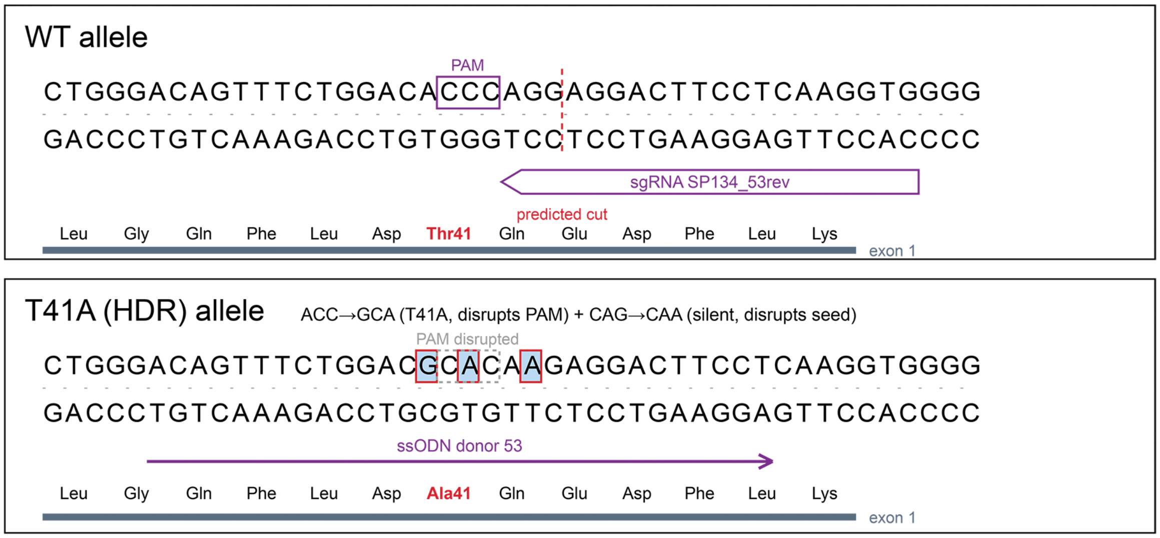


**S4C**

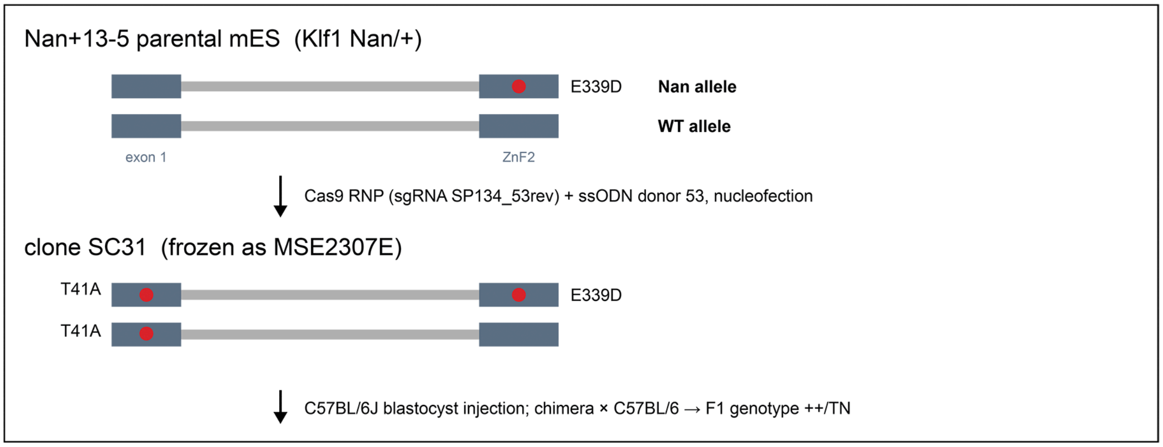


**S4D**

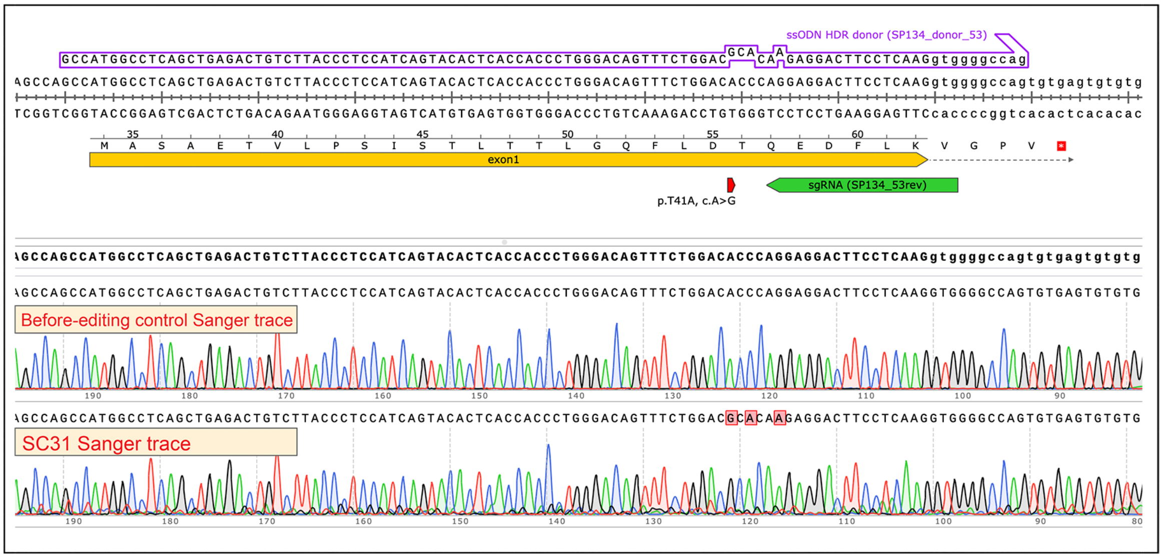

**Figure S4. Generation and validation of the Klf1 T41A ES cell line.**

**(A)** Schematic of the mouse EKLF/KLF1 protein showing the positions of the two substitutions at opposite ends of the molecule: T41A within transactivation domain 1 (TAD1, aa 19–60) near the amino terminus, and the Nan substitution E339D within zinc finger 2 (ZnF2) near the carboxyl terminus.

**(B)** Editing strategy at *Klf1* exon 1 (mm39, chr8:85,628,718–85,628,741). Top, wild-type allele showing the sgRNA SP134_53rev protospacer on the antisense strand, its PAM, the predicted Cas9 cleavage site, and the encoded residues including Thr41 within the conserved CKII recognition sequence TQED. Bottom, the allele generated by homology-directed repair with ssODN donor SP134_donor_53. The donor introduces ACC→GCA at the T41 codon (p.T41A, boxed) together with a silent CAG→CAA substitution; the former disrupts the PAM and the latter the seed region of the protospacer, preventing re-cutting of the edited allele.

**(C)** Derivation of the mouse line. Cas9 ribonucleoprotein and ssODN donor were nucleofected into the Nan/+ parental ES line Nan+13-5; clone SC31, carrying T41A on both alleles, one of which also carries E339D, was banked as MSE2307E and injected into C57BL/6J blastocysts. Founder chimeras were crossed to C57BL/6, which contributes an allele wild type at both positions, giving the ++/TN genotype.

**(D)** Validation. Top, annotated *Klf1* exon 1 locus showing the ssODN donor, the sgRNA and the targeted codon. Bottom, Sanger chromatograms of the before-editing control and of clone SC31, with the three substituted bases boxed.

**TABLE S1. CBC comparisons**

| | | RBC | Hemoglobin | HCT% | Retic% |
|---|---|---|---|---|---|
| **BL6 (Charles River)** | **Mean** | **9.36** | **14** | **46** | |
| | Low | 7.26 | 10.85 | 37.25 | |
| | High | Nov-85 | 18.6 | 60 | |
| | n | 244 | 244 | 244 | |
| **++/++ MSE** | **Mean** | **9.54** | **14.12** | **47.45** | **7.76** |
| | Low | 8.41 | 12.3 | 43.1 | 4.49 |
| | High | 10.6 | 15.8 | 54.1 | 12.92 |
| | n | 6 | 6 | 6 | 6 |
| **++/TN** | **Mean** | **9.62** | **13.51** | **47.62** | **12.02** |
| | Low | 5.46 | 6.9 | 23.8 | 4.01 |
| | High | 10.78 | 16.5 | 56.7 | 23.33 |
| | n | 11 | 11 | 11 | 11 |

**TABLE S2. Oligos for T41A check of Nan-MSE mice**

SP134_F1 (screening Fwd)
GCCTGGGTCTTATCAGGGAAGAC
SP134_R1 (screening Rev)
CCCAAACAAGGCTCAGAGGCTC
SP134_seq
CCAATCAGATGTGGGTGGGC
SP134_seq_R (sequencing primer)
GGCTCTCCCACTCCTCCACC
SP134_53rev T41 sgRNA)
CACCTTGAGGAAGTCCTCCT

T41_check_F
TGGGACAGTTTCTGGACACCCAG (to be used with SP134_R1)
T41A_check_F
TGGGACAGTTTCTGGACGCACAA
T41_check_R
CACCTTGAGGAAGTCCTCCTGGGT (to be used with SP134_F1)
T41A_check_R
CACCTTGAGGAAGTCCTCTTGTGC
